# Quantification of Subthreshold Neuromodulation for Exposure Safety Guidelines at Low Frequencies

**DOI:** 10.64898/2026.12.22.776185

**Authors:** Carolina Camacho Cadena, Joaquín Gázquez, Wout Joseph, Emmeric Tanghe, Thomas Tarnaud

## Abstract

The IEEE International Committee on Electromagnetic Safety (ICES) and the International Commission on Non-Ionizing Radiation Protection (ICNIRP) established unintended neuromodulation of the central nervous system (CNS) as an adverse effect of human exposure to low frequency electromagnetic fields (LF EMFs). Limits on the allowable *in situ* electric field exposure of cortical cells are based on axon models at rest. However, these models do not consider ongoing endogenous activity in the brain nor realistic cortical cell morphology. As a result, it is unknown whether current guidelines protect against cortical subthreshold neuromodulation. Our research quantifies subthreshold neuromodulation effects of cortical cell exposure to LF EMFs for safety guidelines using morphologically realistic pyramidal cell models. We introduce *A*_0.7_, a new metric estimating the minimum electric field (EF) strength in V/m that produces neuromodulation similar in magnitude to transcranial direct current stimulation (tDCS) studies. We simulate *A*_0.7_ for 15 morphologically realistic cells spanning 4 cortical layers and 3 cell types. The cells are exposed to up to 5 cell-specific EF directions: aligned to the somatodendritic axis, and maximum depolarization of basal dendrites, apical dendrites, soma and axon. Our results suggest that exposure limits are conservative, as *A*_0.7_ in root mean square is above the IEEE ICES restricted environment limits by factors of 7.11–128 and above ICNIRP occupational exposure limits by factors of 4.53–50.0 for frequencies spanning 1 Hz to 100 kHz.

## I. Introduction

EXPOSURE to low-frequency (LF) electromagnetic fields (EMFs) occurs near applications such as induction heating, wireless power transfer, and electronic article surveillance systems [1], [2]. The IEEE International Committee on Electromagnetic Safety (ICES) and the International Commission on Non-Ionizing Radiation Protection (ICNIRP) set international standards and guidelines that limit human exposure to EMFs [3], [4]. For frequencies below 100 kHz, the established adverse effects are unintended neuromodulation in the central nervous system (CNS) and pain perception in the peripheral nervous system (PNS) [3], [4]. Dosimetric reference limits (DRLs) from IEEE ICES and basic restrictions (BRs) from ICNIRP limit the internal (*in situ*) electric field exposure to protect against these adverse effects. Exposure limits are updated periodically to account for the latest research, and ICNIRP is now revising its LF guidelines [5]. Thus, new computational evidence on unintended neuromodulation due to LF EMF exposure is of particular relevance.

Current exposure guidelines base LF limits on computational nerve excitation and phosphene data [3], [4]. For nerve excitation in the CNS, DRLs and BRs use the spatially extended nonlinear node (SENN) model to calculate the excitation threshold of a myelinated axon [3], [6], [7]. An excitation threshold is the minimum *in situ* electric field amplitude that generates an action potential in a neuron at rest, that is, in the absence of endogenous activity. The SENN model does not account for the full morphology of cortical neurons, which contain a soma, dendrites, and axon collaterals. As a result, a task group within IEEE ICES Technical Committee 95 Subcommittee 6 explores the effects of LF EMF exposure on morphologically realistic neuron models. In particular, Gázquez *et al*. [8] calculate excitation thresholds for frequencies below 100 kHz with 25 morphologically realistic cell models [9], [10] that span five cell types, six cortical layers, and three magnetic field directions. Their excitation thresholds vary with cell type, field direction, and frequency. Studies with the same cell models also find that membrane polarization varies with field direction and cell type [11], [12].

However, the excitation threshold does not model a neuron in an active cortex, where it receives synaptic input from other cells. Subthreshold neuromodulation changes the excitability of a neuron without directly generating an action potential. For instance, transcranial direct current stimulation (tDCS) induces neuromodulation by applying weak electric fields to the cortex [13], [14]. Typical tDCS produces a cortical electric field near 1 V/m and polarizes neurons by less than 1 mV [15]. Human studies often measure cortical excitability by applying transcranial magnetic stimulation (TMS) to the motor cortex and recording the motor evoked potential (MEP). Anodal tDCS increases the MEP amplitude by approximately 30% [13], [14].

Excitatory and inhibitory postsynaptic potentials move the membrane potential toward or away from the firing threshold. Thus, endogenous activity influences the neural response to a subthreshold field. In [16], continuous subthreshold EMF exposure reduces the endogenous excitatory input that a SENN model needs to generate an action potential. Nerve excitation thresholds used for the exposure limits omit endogenous synaptic input and do not include this interaction. Instead, retinal phosphene thresholds are used to derive LF restrictions for the CNS [3], [4]. A computational metric that quantifies subthreshold effects in the cortex, for direct comparison with the exposure limits, is therefore needed. A review of computational exposure assessment also identifies this gap [17].

The goal of this paper is to investigate for the first time cortical subthreshold neuromodulation in the context of LF exposure guidelines using morphologically realistic neuron models and synaptic input in the frequency range of 1 Hz to 100 kHz. We make the following novel contributions:

- We define and provide a computational metric, *A*_0.7_: the minimum *in situ* electric field amplitude that reduces the synaptic input required for a spike probability of 0.5 to 70% of its baseline value. The target value of 70% is chosen so that the results can be interpreted as an exposure limit that prevents an increase in cell excitability that is similar in magnitude to the cortical modulation measured in tDCS studies [13], [14]. To the best of our knowledge, no previous computational metric quantifies cortical subthreshold neuromodulation in the field units of the exposure limits.
- We simulate cell-specific synaptic input in 15 morphologically realistic pyramidal cell models of cortical layers 2/3, 5, and 6. The electrophysiological response of the mdoels are validated by [9], [10] against experimental data. No previous comparison with exposure limits uses these models with ongoing synaptic activity.
- We determine *A*_0.7_ for uniform electric fields aligned with the somatodendritic axis and with the directions that maximize depolarization in the axonal, apical dendritic, basal dendritic, and somatic compartments.

We test the effects of cell type, frequency, and field direction, compare *A*_0.7_ with the excitation thresholds of the same cells and directions and with SENN thresholds, and compare the worst-case *A*_0.7_ with the IEEE ICES and ICNIRP limits. The metric and results are intended for standardization bodies such as IEEE ICES and ICNIRP, as computational evidence for the revision of the LF exposure limits, and for exposure studies that quantify cortical subthreshold effects.

## II. Methods

### A. Neuron Models and Synaptic Input

Fig. 1(a) shows the 15 morphologically realistic cell models used in this study. The models are derived from a reconstructed juvenile rat somatosensory cortex microcircuit [9]. Following [10], the cell models are scaled and modified to represent adult human cortical cells. Three excitatory pyramidal cell types are chosen based on their low excitation thresholds and relative abundance [8], [10]: layer 2/3 pyramidal cells (L2/3 PC), layer 5 thick tufted pyramidal cells (L5 TTPC2), and layer 6 tufted pyramidal cells projecting to layer 4 (L6 TPC-L4). Each cell type contains five morphological clones that vary in their branch angles and section lengths.

**Fig. 1.**
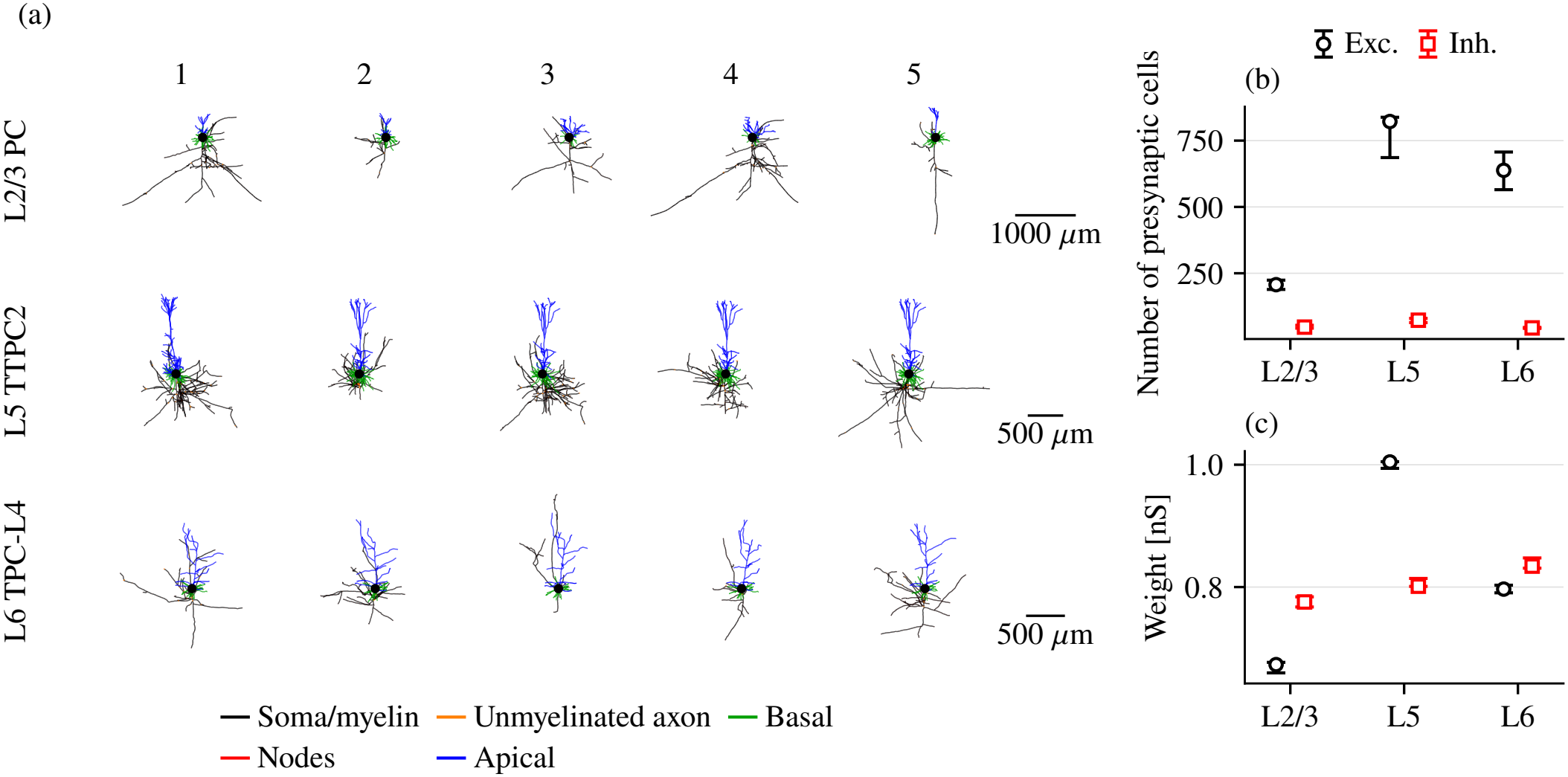
Morphologically realistic pyramidal cell models and their synaptic input. (a) Five morphological clones per cell type; scale bars apply within each row. (b) Number of excitatory and inhibitory presynaptic cells. (c) Synaptic weights. Markers and error bars in (b) and (c) show medians and interquartile ranges (IQR) across five clones per cell type. For (c), the median synaptic weight is first calculated over all contacts of each input type within each clone. PC: pyramidal cell; TTPC2: thick tufted pyramidal cell, type 2; TPC-L4: tufted pyramidal cell projecting to layer 4. L2/3, L5, and L6 indicate cortical layers 2/3, 5, and 6, respectively.

Fig. 1(b) and (c) summarize the presynaptic cells and synaptic weights assigned to each cell model by the connectivity rules of [9]. As in [9], each presynaptic cell is represented in NEURON [18] as a NetStim source that generates a Poisson spike train with a mean interspike interval of 100 ms. Each presynaptic cell sends input to its assigned synapses through NetCon connections, which have the synaptic weights, type (excitatory or inhibitory), conduction delays, and short-term plasticity of [9]. Simulations use a temperature of 37 °C and a backward Euler solver with a time step of min(1/(100 *f*), 0.025 ms) for the EF frequency *f* .

### B. Electric Field Exposure

At the spatial scale of one neuron and for the frequencies considered here, the quasistatic approximation decouples the extracellular potential into a spatial and a temporal factor. Both factors follow the electric field (EF) coupling of [10]. For a polar angle *θ* and an azimuthal angle *ϕ*, the unit field components are *E*_*x*_ = sin *θ* cos *ϕ, E*_*y*_ = sin *θ* sin *ϕ*, and *E*_*z*_ = cos *θ*. For uniform EF exposure, the spatial factor *e*_*s*_ of a compartment centered at (*x, y, z*) is

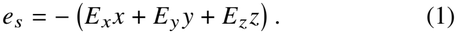

The temporal factor uses a rectangular stimulus window *s* (*t*) that equals 1 during the exposure and 0 outside. The extracellular potential of a compartment for static polarization is *V*_*e*_(*t*) = *A e*_*s*_ *s*(*t*). For a sinusoidal field with peak amplitude *A*, frequency *f* , and turned on at *t* = 1 ms it is

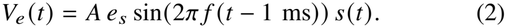

The resulting potential is coupled to every model compartment through the extracellular mechanism of NEURON [10], [19]. The same spatial factor is used for the static direction search and for the sinusoidal exposures; only the temporal factor changes. The simulated frequencies are 1, 10, 20, 25, 100, 400, 760, 1000, 3000, 3350, 10 000, and 100 000 Hz. This grid includes the frequencies at which the LF limit curves of IEEE ICES and ICNIRP change slope [3], [4].

Every cell is exposed to uniform EFs in up to five directions: the somatodendritic direction, which points from the apical tuft to the soma and is aligned to the somatodendritic axis, and the peak depolarization directions of the basal dendrites, apical dendrites, soma, and axon. The somatodendritic direction provides a common exposure direction. Following [11], a peak depolarization direction is defined as the EF direction that produces the largest membrane depolarization in a selected compartment class. To find a peak depolarization direction, the polar and azimuthal angles are sampled in 15° steps, and a 1 V/m static EF is applied for 500 ms, so that the membrane polarization reaches steady state [11]. For any given cell, the somatic direction maximizes depolarization at the soma. The axonal, apical, and basal directions maximize the maximal depolarization over all the terminal compartments of the corresponding arbor, because terminals show the largest field-induced polarization in previous models [10], [11].

### C. Subthreshold Metric A_0.7_

Fig. 2 shows how tDCS-like subthreshold neuromodulation is quantified with the proposed metric, *A*_0.7_. As illustrated in Fig. 2(a), neuron excitability is represented with spike probability curves as a function of the synaptic drive. For an EF exposure of amplitude *A*, frequency *f* , and direction *d* = (*θ, ϕ*) , a fraction *p* of the cell’s presynaptic cells is randomly chosen to transmit their Poisson spike trains to their assigned synapses. The active presynaptic fraction *p* ranges from 0 to 1 in increments of 0.05. Every combination of *p, A, f* , and *d* is repeated for 50 trials, each with a different random selection of presynaptic cells. A trial lasts 150 ms or one period, whichever is longer, and has a 1 ms delay before stimulation. A spike is recorded when the membrane potential at the center of the soma exceeds −20 mV. Spike probability *P*_spike_ is the number of trials with at least one spike divided by 50.

**Fig. 2.**
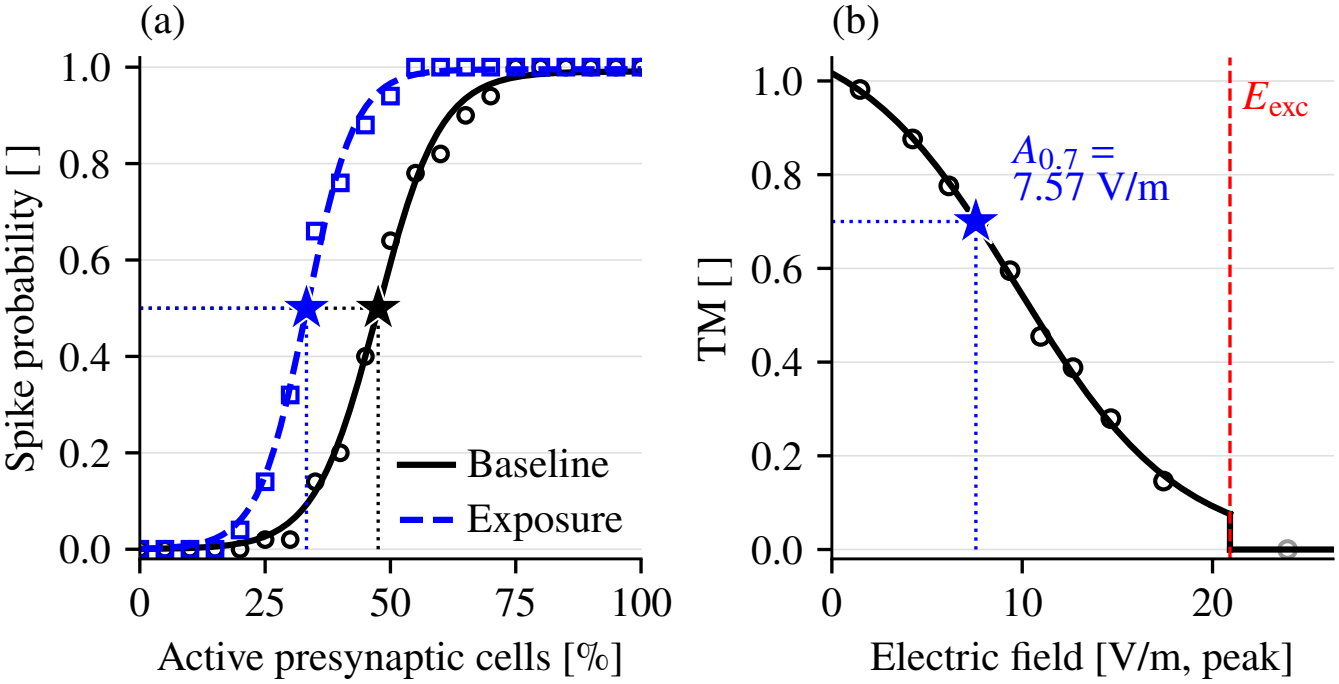
Definition of *A*_0.7_ for L2/3 PC clone 2 exposed to a uniform 100 Hz electric field aligned to the somatodendritic direction. (a) Baseline and exposed spike probability as a function of the percentage of active presynaptic cells. The exposed curve is for a peak amplitude of 7.70 V/m. Lines are the fitted sigmoids of (3), and stars mark the midpoints *p*_50_ at a spike probability of 0.5. (b) TM at 9 sampled field amplitudes below the excitation threshold *E*_exc_ with the fitted sigmoid. The blue star marks *A*_0.7_ = 7.57 V/m, where the fit crosses TM = 0.7.

A sigmoid is fitted to the spike probability of each exposure condition (*A, f* , *d*) and each baseline condition (i.e., in the absence of EF exposure) as a function of *p*. Because spikes are all-or-none and the synaptic input is stochastic, the spike probability rises sigmoidally from 0 to 1 with increasing drive [20], [21]. The fitted curve is

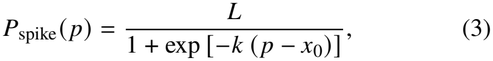

with plateau *L*, slope *k*, and inflection point *x*_0_. To separate exposure effects from the selection of presynaptic cells, a base seed of 0 is set, such that a given trial uses the same subset of presynaptic cells in the exposure and baseline conditions. The midpoint *p*_50_ is the value of *p* at which the fitted spike probability equals 0.5. The baseline midpoint 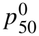 is obtained from the baseline spike probability, and the exposure midpoint 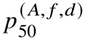 from the spike probability of the cell exposed to a uniform EF of amplitude *A*, frequency *f* , and direction *d*. For conditions where the EF alone elicits a spike (i.e., *P*_spike_ (0) = 1), *p*_50_ is set to 0.

The change in cell excitability for an exposure condition (*A, f* , *d*) is quantified with the ratio of the exposure and baseline midpoints, which defines the threshold multiplier (TM),

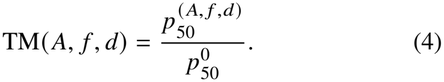

A TM < 1 indicates that the EF exposure lowers the synaptic input that the cell needs to reach a spike probability of 0.5. Thus, a decrease in TM denotes an increase in cell excitability due to EF exposure.

We define the subthreshold metric *A*_0.7_ of a given cell, frequency, and direction as the EF amplitude that results in a TM of 70%,

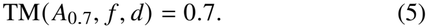

The target value is motivated by tDCS studies that report an increase in cortical excitability of approximately 30% [13], [14]. As demonstrated in Fig. 2(b), *A*_0.7_ is estimated by fitting a sigmoid similar to (3) to TM as a function of *A* (with *k* < 0). The sigmoid is fit with 5–15 (median = 9) amplitudes selected over the TM transition from 1 to 0 and below the excitation threshold. *A*_0.7_ is calculated by solving the fit for TM = 0.7,

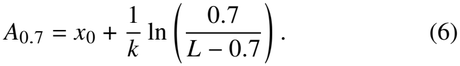

The L2/3 PC clone 2 is chosen for the convergence analysis because it has the fastest simulations. The convergence analysis uses an exposure condition of 100 Hz uniform EF aligned to the somatodendritic axis. The convergence of this protocol is tested (Section III-A): 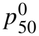 against a reference of 300 trials and against a reference trial duration of 1000 ms (default: 50 trials and 150 ms trial duration), *A*_0.7_ against a reference of 30 sampled amplitudes (default: 10 amplitudes), and TM over ten base seeds at a fixed amplitude.

### D. Data Analysis

We investigate the effects of cell type, frequency, and EF direction on *A*_0.7_ with linear mixed-effects models (LMEs) fitted with fitlme by maximum likelihood in MATLAB R2025b [22]. Since the frequencies are non-uniformly spaced and span five orders of magnitude, log_10_ *A*_0.7_ is the response and frequency enters as a categorical factor. Furthermore, since an EF direction (*θ, ϕ*) can be the peak depolarization direction for more than one compartment class, the effects of EF alignment to basal, somatic, axonal, and apical compartments are entered as separate factors and averaged over shared compartment classes. Thus, the full model is

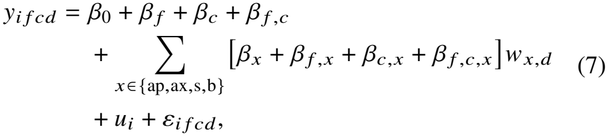

where *y*_*ifcd*_ = log_10_ *A*_0.7_ for cell model *i* of cell type *c* exposed to an EF of frequency *f* and field direction *d*; *β*_0_ is the intercept; *β*_*f*_ is the fixed effect of frequency *f* ; *β*_*c*_ is the fixed effect of cell type *c*; ap, ax, s, and b are the apical, axonal, somatic, and basal compartment classes, respectively; *β*_*x*_ is the fixed effect of EF alignment to compartment class *x*; *w*_*x,d*_ = *x*_*d*_/∑_*x* ∈*X*_ *x*_*d*_, where *X* is the set of all compartment classes and *x*_*d*_ is a dummy variable equal to 1 if *d* is the peak depolarization direction of *x* and 0 otherwise; 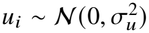 is the random intercept of cell *i*; and *ε* ∼ *N* (0, *σ*^2^) is the residual. Variables *β* with comma separated subscripts are fixed effects of interactions between parameters. Treatment coding is used with 1 Hz, L2/3 PC, and the somatodendritic direction as reference. Fixed effects are tested with an F-test per term (anova, MATLAB R2025b) [22]. Stepwise regression is used to find the significant effects by iteratively removing the factor with the highest p-value until all factors are significant (*p* < 0.05). The reduced model is

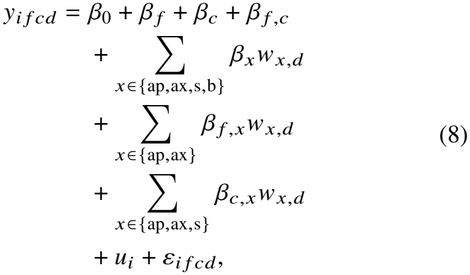

Post hoc pairwise comparisons are F-tests on linear contrasts of the fixed effects from the reduced model (coefTest with Satterthwaite degrees of freedom, MATLAB R2025b) [22]. The p-values for pairwise comparisons between cell types are Holm corrected over 144 tests (3 cell types, 12 frequencies, 4 cell type-direction interactions). Similarly, p-values for EF direction comparisons are Holm corrected over 259 tests (2 directions with cell type and frequency interactions, 1 direction with cell type interactions only, 1 direction with no interactions).

### E. Comparison with Excitation Thresholds and Exposure Limits

We investigate the effect of ongoing synaptic activity by comparing *A*_0.7_ with the excitation threshold *E*_exc_ of the same cell model, frequency, and field direction. Excitation thresholds are determined without synaptic input, following the methods of [8]. *E*_exc_ is the smallest amplitude that generates an action potential, found with a binary search with 0.01% precision [8]. Both *A*_0.7_ and *E*_exc_ are peak amplitudes in V/m.

The relationship between log_10_ *A*_0.7_ and log_10_ *E*_exc_ is analyzed with the Pearson correlation coefficient *R* (SciPy 1.18.1, pearsonr) [23] for all 804 exposure conditions. The ratios *A*_0.7_ / *E*_exc_ are calculated for each cell model, frequency, and unique field direction and summarized by frequency with the median and interquartile range (IQR).

*A*_0.7_ and *E*_exc_ are compared with the SENN excitation thresholds from EONS [24], [25]. Five membrane models are used: Hodgkin–Huxley (HH), Frankenhaeuser–Huxley (FH), Chiu–Ritchie–Rogart–Stagg–Sweeney (CRRSS), Schwarz–Eikhof (SE), and Schwarz–Reid–Bostock (SRB). *A*_0.7_ and *E*_exc_ are summarized per frequency with the median and IQR over all cells and directions.

*A*_0.7_ is compared with the IEEE ICES and ICNIRP exposure limits [3], [4]. The limits are given as root mean square (rms) values, so the peak metric is converted to rms values. At each frequency, the worst case is the smallest *A*_0.7,rms_ over all cells and directions. The worst-case factor (WCF) is calculated by dividing the worst case by the IEEE ICES dosimetric reference limit (DRL) for the restricted environment (the lower of the brain and other tissue limits) [3] and by the ICNIRP occupational basic restriction (BR) for central nervous system tissue of the head [4]. The safety factors of the guidelines are applied to *A*_0.7_. The ratio *r* = WCF/ SF is calculated with safety factors SF = 3 for IEEE ICES and SF = 5 for ICNIRP [3], [4].

## III. Results and Discussion

### A. Convergence Analysis

Fig. 3 shows the convergence analysis of simulation parameters using an L2/3 PC and 100 Hz exposure aligned to the somatodendritic axis. Fig. 3(a) shows the median relative error of 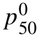 reduces from 2.92% at 10 trials to 0.39% at 200 trials with the default of 50 trials having a 1.19% relative error. Fig. 3(b) shows that the relative error of 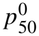 for trial duration reduces from 63.0% at 50 ms to 0.0% at 300 ms, with the default of 150 ms having a relative error of 2.88%.

**Fig. 3.**
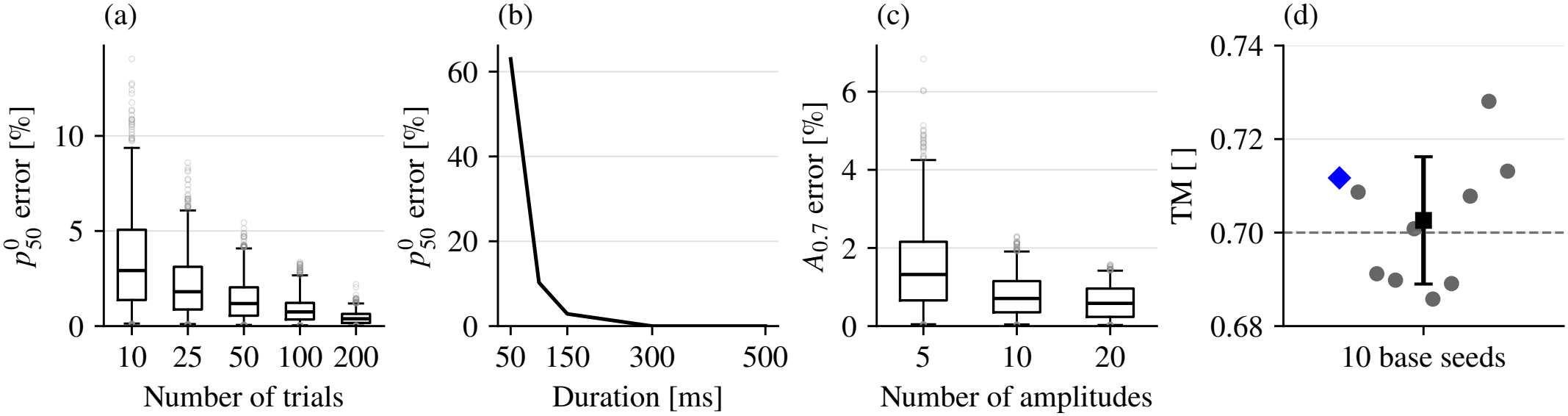
Numerical convergence of the protocol for L2/3 PC clone 2 at 100 Hz in the somatodendritic direction. (a) Error of the baseline midpoint 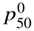 relative to 300 trials at 150 ms, over 1000 random trial subsets per trial count. Boxes show quartiles, whiskers the 2.5th–97.5th percentiles. (b) Error of 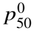 for shorter trial durations relative to 1000 ms. (c) Error of *A*_0.7_ fitted with *n* = 5, 10, 20 amplitudes relative to 30 amplitudes, for 1000 random subsets of *n* amplitudes over the TM transition range. (d) TM for ten base seeds at a fixed amplitude of 7.57 V/m. The blue diamond identifies seed 0. The square and bar show *μ* ± *σ*; the dashed line marks TM = 0.7.

Fig. 3(c) shows that 10 amplitudes bracketing TM = 0.7 estimate *A*_0.7_ with a median error of 0.71% relative to the 30-amplitude reference, compared with 1.32% for 5 amplitudes and 0.58% for 20 amplitudes. Fig. 3(d) shows the TM of a 7.57 V/m EF exposure across ten base seeds. The TM for the base seed used in this study falls within one standard deviation of the mean (*μ* ± *σ* = 0.703 ± 0.014).

Thus, the parameter settings used in this study change results by less than 3% relative to the reference settings.

### B. Direction-Dependent Depolarization

Fig. 4 shows the membrane depolarization of each compartment class induced by the EF aligned to the somatodendritic direction and the peak depolarization directions. By definition, membrane depolarization in a compartment class is always larger when exposed to its peak depolarization direction compared to the somatodendritic direction. The mean difference in depolarization is largest in the axonal compartment (0.251 mV) followed by the apical compartment (0.189 mV), the basal compartment (0.02 mV), and the soma (0.002 mV). The magnitude of polarization in each compartment class matches [11], from which the methods for peak depolarization directions are derived.

**Fig. 4.**
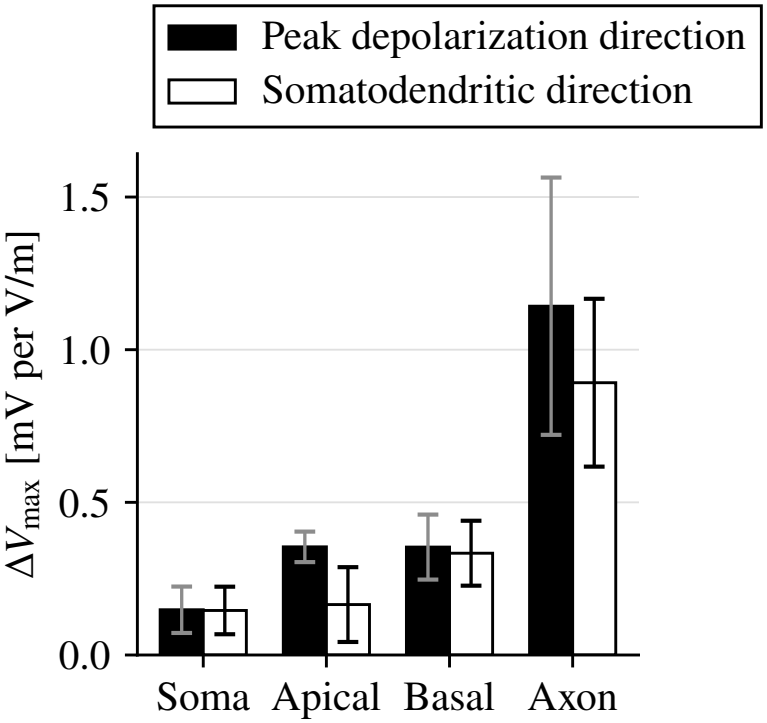
Largest depolarization per 1 V/m DC over 15 cells for each compartment class. Bars and error bars show *μ* ± *σ* for EF exposure in the peak depolarization direction of the corresponding compartment class and the somatodendritic direction.

### C. Frequency, Cell Type, and Field Direction

Table I lists the LME ANOVA results of (8), which has 13 fixed effects (including the intercept), compared to 20 fixed effects in the full model. The effects of frequency, cell type, and field directions on *A*_0.7_ are significant (*p* < 0.01). Furthermore, the interaction terms suggest the following: cell type effects vary by frequency; the effects of the apical and axonal directions vary by frequency; the effects of the apical, axonal, and somatic directions vary by cell type.

**TABLE I.**
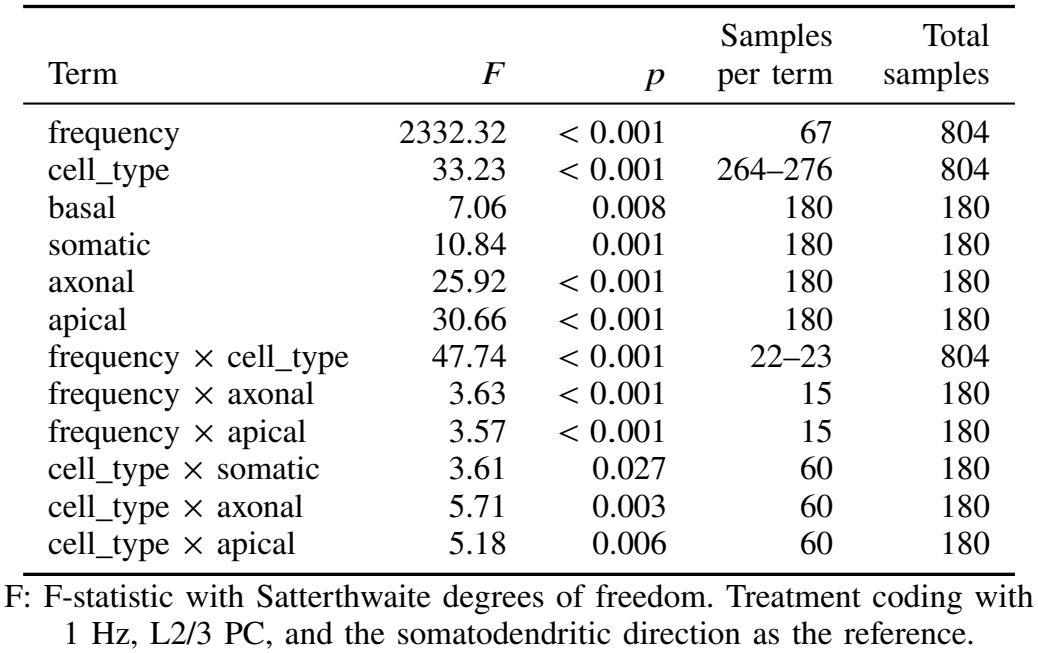
F-Tests of the fixed effects from the reduced lme model (8)

Fig. 5(a) shows *A*_0.7_ as a function of frequency for each cell type. Post hoc comparisons of fixed effects involving cell type are significant (*p*_holm_ < 0.05) below 100 Hz. In particular, at 1, 10, 20 and 25 Hz, *A*_0.7_ is significantly lower for L2/3 PC than L5 TTPC2 and L6 TPC-L4 by factors of 1.65–1.96 and 2.29–2.80, respectively. Between 100 Hz and 100 kHz, there is no significant difference between L2/3 PC and the other cell types. At 10 kHz, *A*_0.7_ is significantly larger for L6 TPC-L4 than L5 TTPC2 by factors of 1.61–1.77. At 1 Hz, 3.35 kHz, and 100 kHz, *A*_0.7_ is significantly larger for L6 TPC-L4 than L5 TTPC2 only for EF exposure in the apical direction (1.66× larger at 1 Hz and 1.60× larger at 3.35 kHz and 100 kHz).

**Fig. 5.**
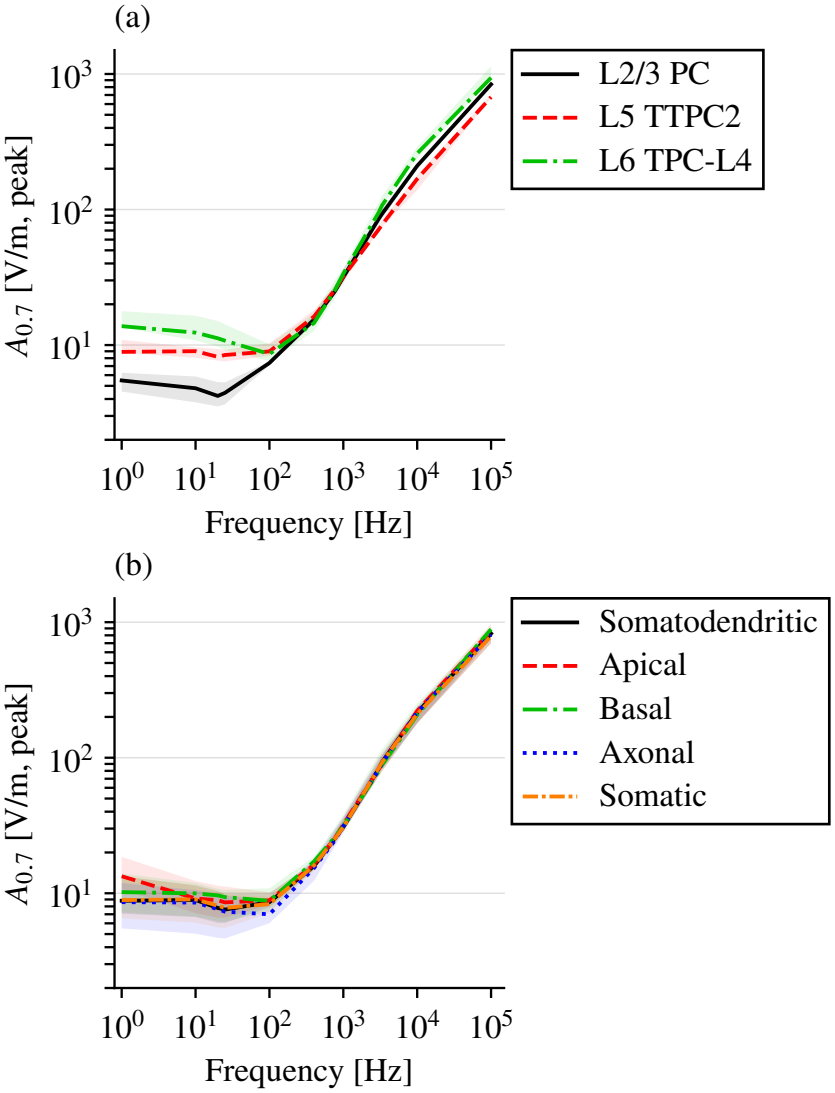
*A*_0.7_ versus frequency. Lines and bands show median and IQR. (a) Grouped by cell type. Value of each clone is the median over its unique EF directions. (b) Grouped by EF direction.

Fig. 5(b) shows *A*_0.7_ as a function of frequency for the EF directions. At 1 Hz, *A*_0.7_ is significantly larger for EF exposure in the apical direction than in the somatodendritic, basal, and somatic directions by factors of 1.32–1.46, 1.26–1.39, and 1.38–1.45, respectively. Outside of 1 Hz, differences in EF direction effects depend on cell type. For L2/3 PC at 1, 10, 20, 25, and 100 Hz, *A*_0.7_ is significantly smaller for exposure in the axonal direction than in the somatodendritic, apical, and basal directions by factors of 1.31–1.33, 1.29–1.76, and 1.37– 1.40, respectively. For L5 TTPC2, *A*_0.7_ is significantly smaller for exposure in the axonal direction than in the apical (at 1 Hz) and basal (at 1, 10, 20, 25, and 100 Hz) directions by factors of 1.57 and 1.23–1.25, respectively. For L6 TPC-L4, *A*_0.7_ is significantly smaller for exposure in the axonal direction than in the apical (at 1, 10, 20, 25, and 100 Hz) and basal (at 1, 20, 25, and 100 Hz) directions by factors of 1.26–1.73 and 1.23– 1.24, respectively. For L2/3 PC, *A*_0.7_ is significantly larger for exposure in the basal direction than in the somatic direction by a factor of 1.15 (no frequency dependency for the somatic or basal direction in Table I).

### D. Comparison with Excitation Thresholds

Fig. 6(a) shows that *A*_0.7_ is predicted from the excitation threshold (*E*_exc_) of its corresponding cell model, frequency, and direction by 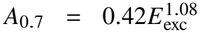, with log_10_ *A*_0.7_ and log_10_ *E*_exc_ strongly correlated (*R* = 0.99, *p* < 0.001). Fig. 6(b) shows *A*_0.7_ compared to *E*_exc_ as a function of frequency. All paired *A*_0.7_ values are below their corresponding excitation threshold, with median ratios *A*_0.7_/*E*_exc_ ranging from 0.45 to 0.72. Interestingly, *A*_0.7_/*E*_exc_ is smallest between 20 Hz (0.47 median, 0.44–0.50 IQR) and 100 Hz (0.45 median, 0.38–0.48 IQR), which may suggest higher sensitivity to subthreshold effects in the frequency range of phosphene effects and power lines. An analysis of *A*_0.7_ in the context of phosphene effects and exposure to power line frequencies is beyond the scope of this study but may be interesting for future work.

**Fig. 6.**
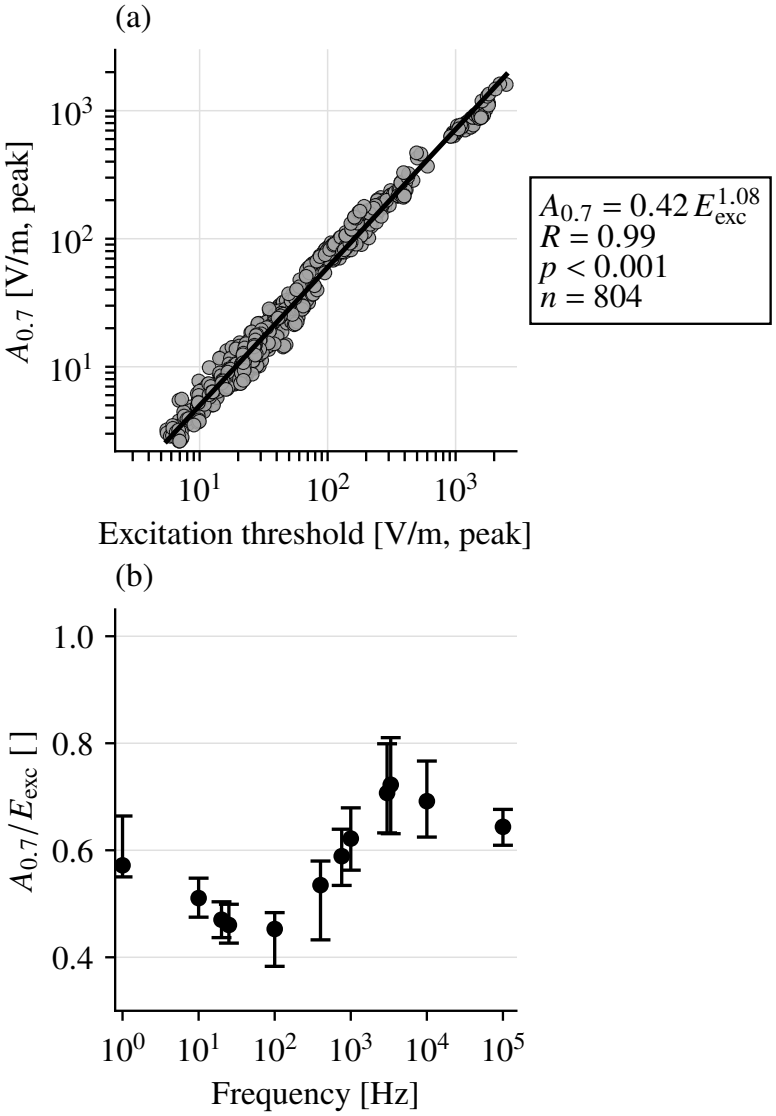
*A*_0.7_ and matching excitation thresholds (*E*_exc_) for all exposure conditions. (a) Correlation between log_10_ *A*_0.7_ and log_10_ *E*_exc_ (Pearson R = 0.99, p < 0.001). Circles are the (*n* = 804) *A*_0.7_ and *E*_exc_ pairs. The black line is the least squares regression on log_10_ *A*_0.7_ and log_10_ 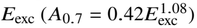. (b) Medians and IQRs of *A*_0.7_/*E*_exc_ ratios per frequency.

### E. Comparison with SENN Models

Fig. 7 shows *A*_0.7_ and *E*_exc_ across frequency compared with SENN excitation thresholds from EONS [24], [25]. Between 1 Hz and 100 Hz, the median *A*_0.7_ and *E*_exc_ change little (1.24-fold decrease and 1.12-fold increase, respectively), whereas the SENN thresholds decrease 9.56–22.2-fold, with the exception of SENN HH, which increases 1.18 fold from 1 Hz to 10 Hz and decreases 9.51 fold from 10 Hz to 400 Hz. At 1 Hz and 10 Hz, the median *A*_0.7_ is the second-lowest threshold, only SENN HH being lower, by factors of 1.43 and 1.06, respectively. Between 20 Hz and 400 Hz, the median *A*_0.7_ lies between the SENN thresholds: above SENN HH and FH by factors of 1.05–17.7, and below SENN CRRSS, SE, and SRB by factors of 1.02–3.15. Between 760 Hz and 10 kHz, it exceeds all five SENN thresholds, by factors of 1.17–30.0, and at 100 kHz it remains above all SENN thresholds except SE by factors of 1.67–6.90. Thus, whereas *A*_0.7_ follows *E*_exc_ (cf. Fig. 6), neither *A*_0.7_ nor *E*_exc_ follows the SENN thresholds, suggesting that morphologically realistic and biophysically detailed cortical cell models predict a different frequency dependence for both subthreshold and suprathreshold limits compared to SENN models.

**Fig. 7.**
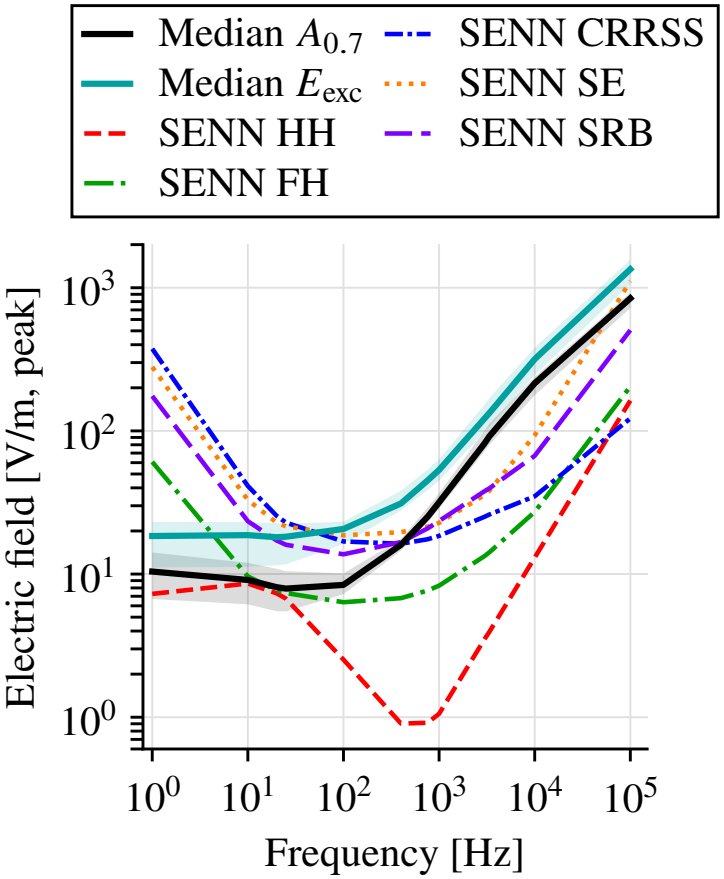
*A*_0.7_ and matching excitation threshold (*E*_exc_) compared to excitation thresholds from five EONS SENN models. Solid lines and bands show the medians and IQRs for *A*_0.7_ and *E*_exc_ across all exposure conditions. Membrane channel dynamics for SENN models include HH: Hodgkin-Huxley; FH: Frankenhaeuser-Huxley; CRRSS: Chiu-Ritchie-Rogart-Stagg-Sweeney; SE: Schwarz-Eikhof; SRB: Schwarz-Reid-Bostock.

### F. Comparison with Exposure Limits

Fig. 8 shows that the worst-case *A*_0.7,rms_ is above both exposure limits at every frequency from 1 Hz to 100 kHz. Table II shows that the smallest worst-case factor is 7.11 relative to the IEEE ICES limit, at 100 kHz, and 4.53 relative to the ICNIRP limit, at 1 Hz. The lowest worst-case amplitude is 1.86 V/m rms, from an L2/3 PC exposed along its shared somatodendritic, axonal, and somatic direction at 20 Hz and 25 Hz. L2/3 PCs have the worst case at 7 of the 12 frequencies, L5 TTPC2s at 4, and L6 TPC-L4s at 1. The WCF at 8 of the 12 frequencies involves peak depolarization exposure of the axon.

**Fig. 8.**
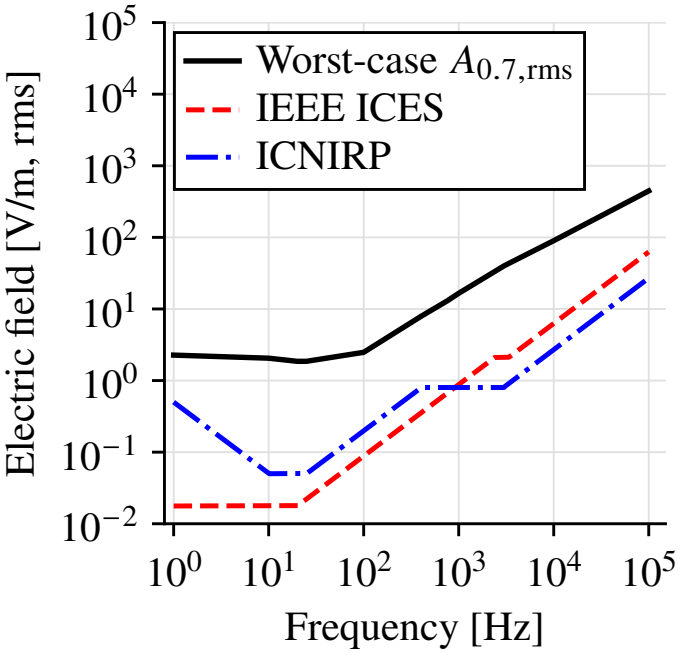
Minimum *A*_0.7,rms_ at each frequency compared with the IEEE ICES restricted-environment DRL and ICNIRP occupational BR. All amplitudes are rms values.

Table II shows that after the safety factors are accounted for, the worst case remains above the exposure limits, with the smallest factor *r* being 2.37 for IEEE ICES at 100 kHz and 1.97 for ICNIRP at 400 Hz.

**TABLE II.**
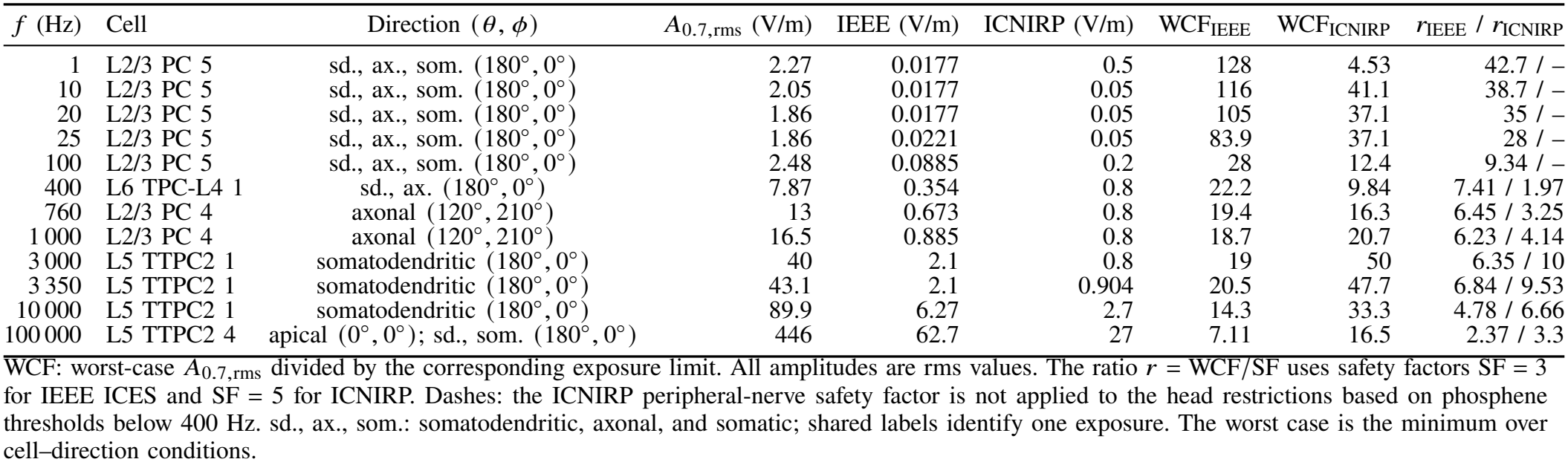
Worst-Case *A*_0.7,rms_ and Worst-Case Factors (WCFs) Relative to the Exposure Limits, per Frequency.

Thus, the IEEE ICES and ICNIRP limits [3], [4] are conservative compared with *A*_0.7_ for the simulated cell models and uniform field exposures, with the smallest WCFs at 100 kHz for IEEE ICES and at 1 Hz for ICNIRP.

## IV. Conclusion

For the first time, cortical subthreshold neuromodulation in the *in situ* electric field units of the LF exposure limits is quantified. We propose *A*_0.7_, where we use morphologically realistic pyramidal cell models with ongoing synaptic input from [9], [10] to simulate the EF exposure that increases cell excitability by 30%, inspired from cortical excitability results of tDCS studies. Our results show that exposure limits are conservative. From 1 Hz to 100 kHz and across EF directions designed to maximally depolarize different parts of the cell (soma, axon, apical and basal dendrites, and somatodendritic axis), the worst-case *A*_0.7,rms_ is 7.11 times the IEEE ICES limits and 4.53 times the ICNIRP limits. When the corresponding safety factors are applied to *A*_0.7,rms_, the values remain above the safety limits by factors of at least 2.37 for IEEE ICES and 1.97 for ICNIRP. Additionally, our results suggest that frequency dependence of *A*_0.7_ is driven by the morphological and biophysical properties of the neuron models, as *A*_0.7_ is predicted by excitation thresholds from matching neuron models, but not by SENN models. Furthermore, *A*_0.7_ is lower than the excitation threshold of matching neuron models for EF exposure in the frequency range of 1 Hz to 100 kHz, with the largest difference occurring at 100 Hz where *A*_0.7_ is 45% (38%–48% IQR) of its excitation threshold. Hence, our results demonstrate that the inclusion of synaptic input lowers EF exposure values relevant for safety guidelines. Since this study uses single cell simulations, all exposure effects are post-synaptic. Future work will extend *A*_0.7_ to neuronal networks and explore different neuromodulation effects, such as spike timing and firing rate. Additionally, future work will simulate *A*_0.7_ across varying exposure conditions and neuron activity, such as neurons embedded in anatomical head models and provided with synaptic input representative of different brain states.

## Code and Data Availability

Links to the code and data of this study will be available upon acceptance of the manuscript.

## Acknowledgment

The computational resources (Stevin Supercomputer Infrastructure) and services used in this work are provided by the VSC (Flemish Supercomputer Center), funded by Ghent University, FWO and the Flemish Government.

This work is supported by the Special Research Fund BOF/STA/202409/029 and the BOF budget bof/baf/4y/2024/01/080.

Claude Opus 5.5 (Anthropic) was used for code optimization, to periodically submit jobs to the high-performance cluster (HPC), and for formatting and resizing of figures and tables. All AI generated code was reviewed and modified by the authors, who take full responsibility for the manuscript.

